# Cross-study meta-analysis of 21 RNA-seq datasets identifies a small recurrent gene core, including CYP9 cytochrome P450s, within largely study-specific insecticide resistance transcriptomes of *Aedes* and *Anopheles* mosquitoes

**DOI:** 10.64898/2026.12.20.775556

**Authors:** Hadia Anjum, Muhammad Ahmar Khan

## Abstract

Insecticide resistance threatens the control of dengue and malaria vectors, and each RNA-seq study of resistant mosquitoes reports hundreds of candidate resistance genes. Whether these signals reproduce across independent studies has not been quantified. We reprocessed 18 public RNA-seq studies of *Aedes aegypti* and *Anopheles gambiae* (149 resistant and 99 comparison samples) from raw reads with one pipeline, combined them by meta-analysis and gene recurrence, calibrated between-study agreement against each study’s own reliability, and tested five predictions, fixed before analysis, in three independent studies of *Aedes albopictus* and *Anopheles arabiensis*. In *Ae. aegypti*, 28 genes were significant in the same direction in at least five of 11 studies, eight times the 3.4 expected by chance (permutation p = 0.003). They include four tandem CYP9 P450 paralogs, one corresponding to the pyrethroid-metabolising CYP9J26, and a CYP6 gene. In *An. gambiae*, recurrence did not exceed chance. Heterogeneity was high (median I² 0.56–0.61), and conservative random-effects meta-analysis found no gene in either species. Beyond the core, genome-wide agreement between studies was near zero (median Spearman r +0.04 and −0.01), far below the studies’ own reliability (about 0.6), and was not explained by precision, signal strength, read depth or expression level. Studies shared 2.1–2.5 times more top-ranked genes than expected, yet these changed in the same direction no more often than a coin flip, and all five out-of-sample predictions failed. Candidate resistance genes should be prioritised by recurrence and consistent direction across independent studies, not by significance in one.

## Introduction

Insecticides continue to serve as the foundation for mosquito-borne disease control. Dengue, which is transmitted primarily by Aedes aegypti, is believed to cause nearly 400 million infections annually (Bhatt et al., 2013), while insecticide-treated bed nets contributed to the prevention of most malaria cases in Africa during 2000-2015 (Bhatt et al., 2015). Resistance to the currently available insecticides poses a threat to this success (Hemingway et al., 2016; Ranson & Lissenden, 2016) and is widespread in the major *Aedes* vectors (Moyes et al., 2017; Dusfour et al., 2019). Insecticide resistance in mosquitoes takes several forms including modification of target site, reduction of cuticular permeability, behaviour change, and increased metabolism-mediated detoxification (Liu, 2015; Kasai et al., 2014). The latter is the most complex form since it is related to the expression regulation of a number of genes of large gene families including cytochrome P450 monooxygenases, esterases, glutathione S-transferases and ABC transporters (David et al., 2013; Vontas et al., 2020).

Functional work has tied a few genes to resistance, among them *CYP6M2* in *Anopheles gambiae* (Mitchell et al., 2012), *CYP6P3* together with duplication of the acetylcholinesterase gene *Ace-1* (Edi et al., 2014), and a sensory appendage protein that binds pyrethroids (Ingham et al., 2020); copy-number variation at resistance loci is common (Lucas et al., 2019). In *Ae. aegypti*, detoxification genes have been catalogued (Strode et al., 2008) and genomic changes mapped by deep targeted sequencing (Faucon et al., 2015). Over-expression and amplification of CYP9J P450s and ABC transporters have been linked to pyrethroid resistance (Bariami et al., 2012), several CYP9J enzymes, including CYP9J26 and CYP9J28, metabolise pyrethroids *in vitro* (Stevenson et al., 2012), and the transcriptome and proteome of one pyrethroid-resistant strain have been profiled in depth (Sun et al., 2021).

RNA sequencing has become the standard technique for detecting such expression changes. It is a common practice to compare resistant mosquitoes to susceptible or non-exposed ones, analyse all genes, and find hundreds to thousands of differentially expressed genes which are then considered potential resistance mechanisms. Two meta-analyses on *Anopheles* have been conducted to detect common characteristics of such studies. The first combined microarray and RNA-seq comparisons from Africa and found common trends including genes other than those belonging to the classical detoxification gene families (Ingham et al., 2018). The second one by Nagi and Ingham included 28 RNA-seq experiments and showed that some genes (e.g., *CYP6P3* and *CYP9K1*) were over-expressed in 22 of 28 (Nagi & Ingham, 2025). This method had certain limitations: differential expression analysis was performed in every study separately because of batch effects and differences in methods between studies; in every study, a resistant population was compared to a susceptible strain; resistance was considered as a single phenotype (Nagi & Ingham, 2025).

The open questions are how similar the entirety of resistance transcriptomes is, what fraction of their divergence reflects noise, and whether experimental design influences the findings. This is important since differential expression analyses have poor reproducibility for small cohorts. With few replicates, the statistical power is low and lists of genes identified in separate studies have poor overlap (Schurch et al., 2016; Baccarella et al., 2018); in cohorts of three replicates per group, median reproducibility in benchmark datasets is less than 0.5 (Degen & Medo, 2025), while heterogeneity of the samples restricts generalisation also in larger cohorts (Cui et al., 2021). Good reproducibility is achievable when technical artefacts are controlled for and a standard reference set is available (Łabaj & Kreil, 2016; SEQC/MAQC-III Consortium, 2014), but batch effects occur frequently in high-throughput datasets (Leek et al., 2010), and the techniques used to remove them can inflate confidence (Nygaard et al., 2016). The problem extends beyond transcriptomics: published findings often fail to replicate (Ioannidis, 2005; Open Science Collaboration, 2015; Baker, 2016), and analysis choices alone can change the conclusions drawn from one dataset (Botvinik-Nezer et al., 2020). Meta-analysis can separate reproducible signal from study-specific effects, but only with harmonised processing and an explicit treatment of between-study heterogeneity (Ramasamy et al., 2008). Most resistance studies, including those analysed here, have three to eight samples per group (Table 1).

**Table 1.** Studies analysed. Design is the comparison each study made (see Experimental procedures). Genes tested are those that passed the expression filter; significant genes have adjusted p < 0.05 within the study.

| **Species** | **Study** | **Design** | **Resistant (n)** | **Comparison (n)** | **Genes tested** | **Significant genes (adj. p < 0.05)** |
|---|---|---|---|---|---|---|
| *Ae. aegypti* | PRJEB15531 | strain-vs-strain | 12 | 9 | 10,090 | 195 |
| *Ae. aegypti* | PRJEB37991 | same-lineage | 12 | 3 | 10,264 | 3,880 |
| *Ae. aegypti* | PRJEB42696 | same-lineage | 3 | 3 | 9,771 | 21 |
| *Ae. aegypti* | PRJNA1111491 | strain-vs-strain | 2 | 3 | 6,585 | 363 |
| *Ae. aegypti* | PRJNA1161151 | same-lineage | 3 | 3 | 10,110 | 566 |
| *Ae. aegypti* | PRJNA1273191 lcy | same-lineage | 3 | 3 | 10,581 | 539 |
| *Ae. aegypti* | PRJNA1273191 perm | same-lineage | 3 | 3 | 10,466 | 268 |
| *Ae. aegypti* | PRJNA1304288 | same-lineage | 6 | 4 | 9,796 | 2,199 |
| *Ae. aegypti* | PRJNA487057 | strain-vs-strain | 3 | 3 | 9,735 | 1,450 |
| *Ae. aegypti* | PRJNA730411 | strain-vs-strain | 4 | 4 | 10,322 | 749 |
| *Ae. aegypti* | PRJNA753843 | strain-vs-strain | 8 | 4 | 10,177 | 1,360 |
| *Ae. aegypti* | PRJNA801226 | strain-vs-strain | 6 | 3 | 11,432 | 3,124 |
| *An. gambiae* | PRJEB38072 | same-lineage | 30 | 15 | 9,024 | 17 |
| *An. gambiae* | PRJEB44777 | strain-vs-strain* | 15 | 4 | 9,422 | 1,572 |
| *An. gambiae* | PRJEB51644 | same-lineage | 15 | 15 | 8,901 | 583 |
| *An. gambiae* | PRJEB60835 | same-lineage | 4 | 4 | 8,057 | 571 |
| *An. gambiae* | PRJNA730212 | same-lineage | 6 | 6 | 8,012 | 574 |
| *An. gambiae* | PRJNA748581 | strain-vs-strain* | 6 | 6 | 9,348 | 2,932 |
| *An. gambiae* | PRJNA750256 | same-lineage | 8 | 4 | 9,325 | 510 |
| *Ae. albopictus* | PRJNA1571630 (resistant vs lab) | strain-vs-strain | 6 | 3 | 11,167 | 2,187 |
| *An. arabiensis* | PRJNA495342 (resistant vs lab) | strain-vs-strain | 12 | 8 | 8,951 | 2,025 |
| *Ae. albopictus* | PRJNA898349 (malathion-resistant vs malathion-susceptible) | same-lineage | 5 | 5 | 13,000 | 260 |
| *Ae. albopictus* | PRJNA898349 (malathion-resistant vs Sebring colony) | strain-vs-strain | 5 | 5 | 13,063 | 6,523 |

\* Labelled strain-vs-strain after earlier results were seen; used only as a sensitivity check.

In the following we describe a cross-study transcriptomic meta-analysis of 21 published RNA-seq studies on insecticide resistance reanalysed from raw data by using a single pipeline. Based on 18 studies on Ae. aegypti and An. gambiae as the discovery dataset, the study seeks to answer four main questions: Which genes are recurrently identified across independent studies more frequently than expected by chance? How concordant are whole studies, when measured by comparison to reproducibility within each study? Is the design of the studies (a selected line versus its corresponding unselected line, or strain versus strain) related to concordance? And, do the patterns observed within the discovery dataset hold in an out-of-sample setting? For this last question, five predictions were defined a priori before analysis of three additional studies on Ae. albopictus and An. arabiensis, and all results are presented. The analysis identifies a recurrent gene core in Ae. aegypti that contains a tandem cluster of CYP9 P450s and shows that most other gene-level signal is study-specific beyond what noise allows; harmonised tables and code are provided as a resource for future resistance studies.

## Results

### Overview

Four results emerge. (i) A core of 28 genes, including four tandem CYP9 P450 paralogs, recurs across *Ae. aegypti* studies at about eight times the chance expectation, whereas recurrence in *An. gambiae* does not exceed chance. (ii) Outside this core, genome-wide agreement between independent studies is close to zero in both species, although each study is internally reproducible. (iii) Studies share more of their most strongly changed genes than chance allows, but those genes change in the same direction no more often than a coin flip. (iv) Five predictions derived from the discovery data, including a design-dependent P450 shift, all failed in three independent studies of two further species.

## The studies analysed

The discovery set gives 19 contrasts from 18 independent studies (12 contrasts from 11 *Ae. aegypti* studies, 7 from *An. gambiae* studies), with 149 resistant and 99 comparison samples in total. The confirmation set adds 4 contrasts from 3 studies in *Ae. albopictus* and *An. arabiensis*. The two sub-contrasts of PRJNA1273191 (lcy and perm) come from one lab and population and are treated as one study wherever independence matters. The number of genes called significant within a study ranges from 17 to 3,880 and follows sample size and design more than biology, so it is not used as evidence in either direction.

Seven of the 18 discovery studies show a difference between resistant and comparison samples in mapping rate or read depth (p < 0.05): four in *Ae. aegypti* (PRJNA730411, PRJNA801226, PRJEB37991, PRJNA1304288) and three in *An. gambiae* (PRJEB44777, PRJEB51644, PRJNA748581). Most differences are small. Equalising depth by thinning reads left the agreement results unchanged (below).

## A recurrent gene core in *Ae. aegypti* includes a CYP9 P450 cluster

Effect sizes vary strongly between studies. Random-effects meta-analysis of the 11 independent *Ae. aegypti* studies (7,930 genes) gives a median heterogeneity I² of 0.56; the conservative Hartung-Knapp method finds no gene with a consistent pooled effect, and DerSimonian-Laird finds 333 (adjusted p < 0.05). In the 7 *An. gambiae* studies (8,287 genes) the counts are 0 and 3 (median I² 0.61). Splitting *Ae. aegypti* by design lowers heterogeneity among the 5 same-lineage studies (median I² 0.34; 1,963 genes with DerSimonian-Laird, none with Hartung-Knapp), whereas the 6 strain-vs-strain studies yield 52 and none. Because DerSimonian-Laird is too liberal when few studies are pooled (IntHout et al., 2014), we treat its counts as descriptive and instead ask a question that tolerates heterogeneity: in how many studies is a gene significant in the same direction?

Counting same-direction significance across studies, and comparing the counts with shuffles of gene labels within each study, gives the numbers in Table 2.

**Table 2.** Genes significant (adjusted p < 0.05) in the same direction in at least the stated number of studies: observed counts against the mean of 300 within-study shuffles of gene labels.

| **Studies in which a gene is significant, same direction (at least)** | ***Ae. aegypti*: observed / expected by chance** | ***An. gambiae*: observed / expected by chance** |
|---|---|---|
| 2 | 3,501 / 2,879 | 734 / 754 |
| 3 | 1,242 / 494 | 59 / 48 |
| 4 | 296 / 52 | 4 / 1.5 |
| 5 | 28 / 3.4 | 1 / 0.0 |
| 6 | 5 / 0.2 | none |

Recurrence in *Ae. aegypti* exceeds chance at every threshold (permutation p = 0.003, the smallest value 300 shuffles allow), and the excess grows with the number of studies, from 1.2 times the expectation at two studies to 2.5 times at three and about eight times at five (Fig. 1a). In *An. gambiae* recurrence is at chance for two studies (p = 0.86) and at most borderline above it at three and four (p = 0.06; Fig. 1b). The single *An. gambiae* gene significant in five studies, ejaculatory bulb-specific protein 3, is expressed in the male reproductive tract, which points to sample composition rather than resistance. Because the shuffle does not model gene-specific detectability, these ratios are upper bounds.

**Fig. 1.**
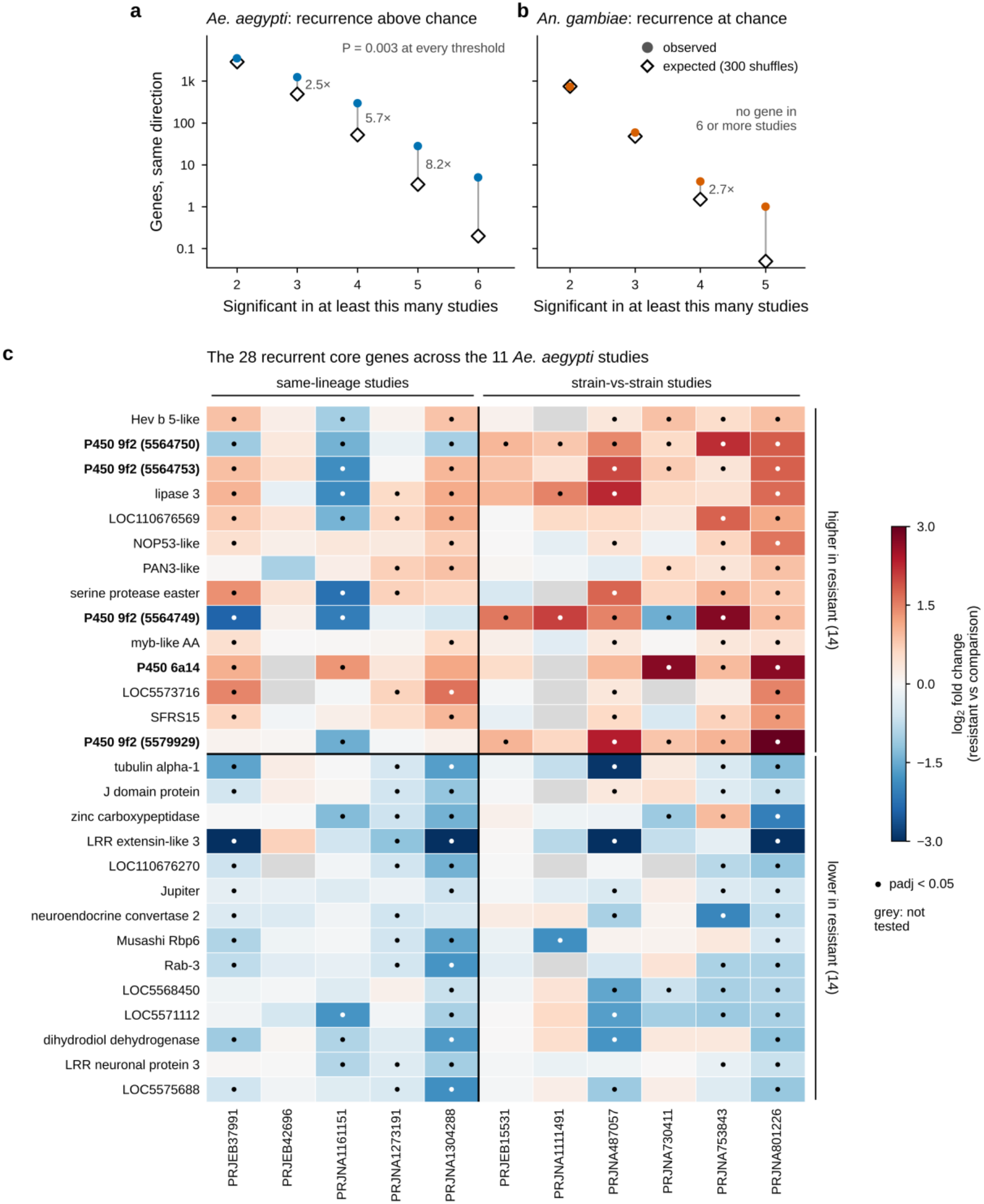
A recurrent gene core in *Ae. aegypti*. (a, b) Number of genes significant (adjusted p < 0.05) in the same direction in at least the stated number of studies (coloured circles), against the number expected when gene labels are shuffled within each study (300 shuffles; open diamonds): (a) *Ae. aegypti*, 11 independent studies; (b) *An. gambiae*, 7 studies. The shuffle ignores gene-specific detectability, so the excess is an upper bound; expected values below 0.05 are drawn at 0.05. (c) Log2 fold change of the 28 genes significant in the same direction in at least 5 *Ae. aegypti* studies (rows; up-regulated above the line, down-regulated below) in each study (columns; same-lineage left of the line, strain-vs-strain right). Dots mark adjusted p < 0.05; grey cells, gene not tested. The two PRJNA1273191 contrasts are combined by fixed-effect pooling. P450 genes are in bold; numbers beside the points in panel a are observed/expected ratios.

The 28 genes significant in the same direction in at least five *Ae. aegypti* studies (Table 3; Fig. 1c) split evenly: 14 are higher and 14 lower in resistant mosquitoes. The clearest biological signal among them is a cluster of four neighbouring P450 paralogs annotated as probable cytochrome P450 9f2 (GeneIDs 5564749, 5564750, 5564753, 5579929), a name RefSeq assigns by similarity to the *Drosophila* CYP9 gene *Cyp9f2*. One of them, GeneID 5564749 (RefSeq XM_001649047), is the transcript that Stevenson et al. (2012) used as the reference sequence for CYP9J26, a P450 they showed to metabolise pyrethroids. CYP9J26 lies in a tandem cluster of CYP9J genes that is over-expressed, and partly amplified, in pyrethroid-resistant *Ae. aegypti* (Bariami et al., 2012), so the four recurrent paralogs most likely belong to this cluster. The core also contains a CYP6 gene, probable cytochrome P450 6a14 (5571382), significant upward in five studies and downward in none.

**Table 3.**
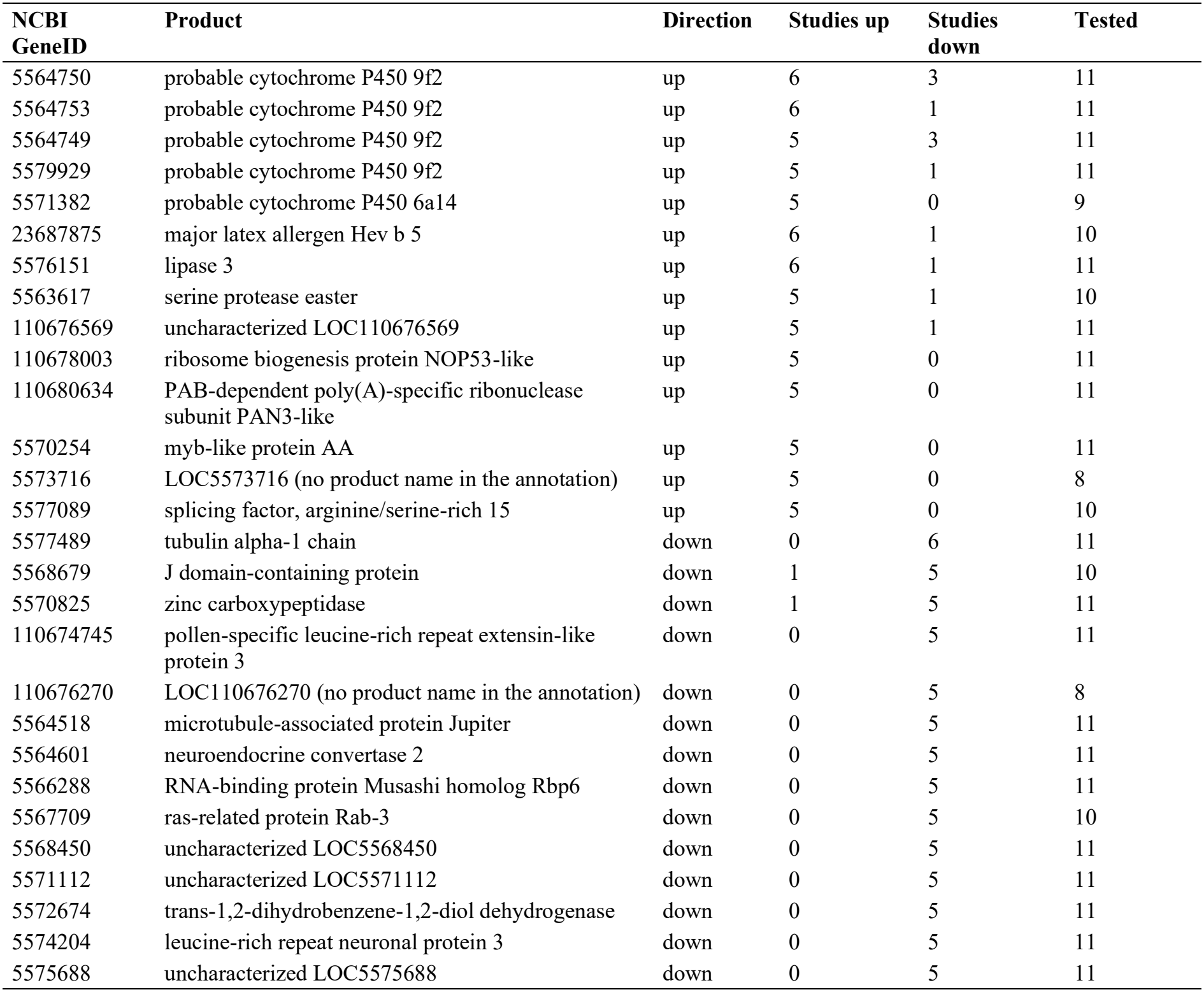
The recurrent *Ae. aegypti* core: genes significant (adjusted p < 0.05) in the same direction in at least 5 of 11 independent studies. Studies up and down count significant calls in each direction; tested is the number of studies in which the gene passed the expression filter. Names are RefSeq product names; GeneID 5564749 corresponds to CYP9J26 (see text).

| **NCBI GeneID** | **Product** | **Direction** | **Studies up** | **Studies down** | **Tested** |
|---|---|---|---|---|---|
| 5564750 | probable cytochrome P450 9f2 | up | 6 | 3 | 11 |
| 5564753 | probable cytochrome P450 9f2 | up | 6 | 1 | 11 |
| 5564749 | probable cytochrome P450 9f2 | up | 5 | 3 | 11 |
| 5579929 | probable cytochrome P450 9f2 | up | 5 | 1 | 11 |
| 5571382 | probable cytochrome P450 6a14 | up | 5 | 0 | 9 |
| 23687875 | major latex allergen Hev b 5 | up | 6 | 1 | 10 |
| 5576151 | lipase 3 | up | 6 | 1 | 11 |
| 5563617 | serine protease easter | up | 5 | 1 | 10 |
| 110676569 | uncharacterized LOC110676569 | up | 5 | 1 | 11 |
| 110678003 | ribosome biogenesis protein NOP53-like | up | 5 | 0 | 11 |
| 110680634 | PAB-dependent poly(A)-specific ribonuclease subunit PAN3-like | up | 5 | 0 | 11 |
| 5570254 | myb-like protein AA | up | 5 | 0 | 11 |
| 5573716 | LOC5573716 (no product name in the annotation) | up | 5 | 0 | 8 |
| 5577089 | splicing factor, arginine/serine-rich 15 | up | 5 | 0 | 10 |
| 5577489 | tubulin alpha-1 chain | down | 0 | 6 | 11 |
| 5568679 | J domain-containing protein | down | 1 | 5 | 10 |
| 5570825 | zinc carboxypeptidase | down | 1 | 5 | 11 |
| 110674745 | pollen-specific leucine-rich repeat extensin-like protein 3 | down | 0 | 5 | 11 |
| 110676270 | LOC110676270 (no product name in the annotation) | down | 0 | 5 | 8 |
| 5564518 | microtubule-associated protein Jupiter | down | 0 | 5 | 11 |
| 5564601 | neuroendocrine convertase 2 | down | 0 | 5 | 11 |
| 5566288 | RNA-binding protein Musashi homolog Rbp6 | down | 0 | 5 | 11 |
| 5567709 | ras-related protein Rab-3 | down | 0 | 5 | 10 |
| 5568450 | uncharacterized LOC5568450 | down | 0 | 5 | 11 |
| 5571112 | uncharacterized LOC5571112 | down | 0 | 5 | 11 |
| 5572674 | trans-1,2-dihydrobenzene-1,2-diol dehydrogenase | down | 0 | 5 | 11 |
| 5574204 | leucine-rich repeat neuronal protein 3 | down | 0 | 5 | 11 |
| 5575688 | uncharacterized LOC5575688 | down | 0 | 5 | 11 |

The four CYP9 copies account for 22 upward and 8 downward calls: they rise in most strain-vs-strain studies but fall in some same-lineage selection experiments (Fig. 1c), and as neighbouring paralogs they count as about one locus. Part of the recurrence comes from a block of four correlated studies (next section), so the core is best read as genes that respond consistently across several studies rather than as five independent replications.

## Outside the core, studies agree far less than their own reliability allows

Genome-wide, independent studies barely agree. Across 65 pairs of *Ae. aegypti* studies the median Spearman correlation of Wald statistics is +0.039 (95% interval from resampling studies: −0.04 to +0.19); only 20% of pairs exceed r = 0.2, and 34% are negative. Across 21 *An. gambiae* pairs the median is −0.013 (−0.25 to +0.09); 52% of pairs are negative and 5% exceed 0.2. This is not because the studies are noisy. Split-half reliability within studies ranges from 0.13 to 0.85, giving a median ceiling for a pair of 0.60 in *Ae. aegypti* and 0.65 in *An. gambiae*. Correcting for that ceiling raises median agreement only to +0.080 (*Ae. aegypti*, 55 pairs with the two PRJNA1273191 contrasts merged) and −0.033 (*An. gambiae*, 21 pairs; Fig. 2a,b). Studies therefore disagree far more than their own noise predicts.

**Fig. 2.**
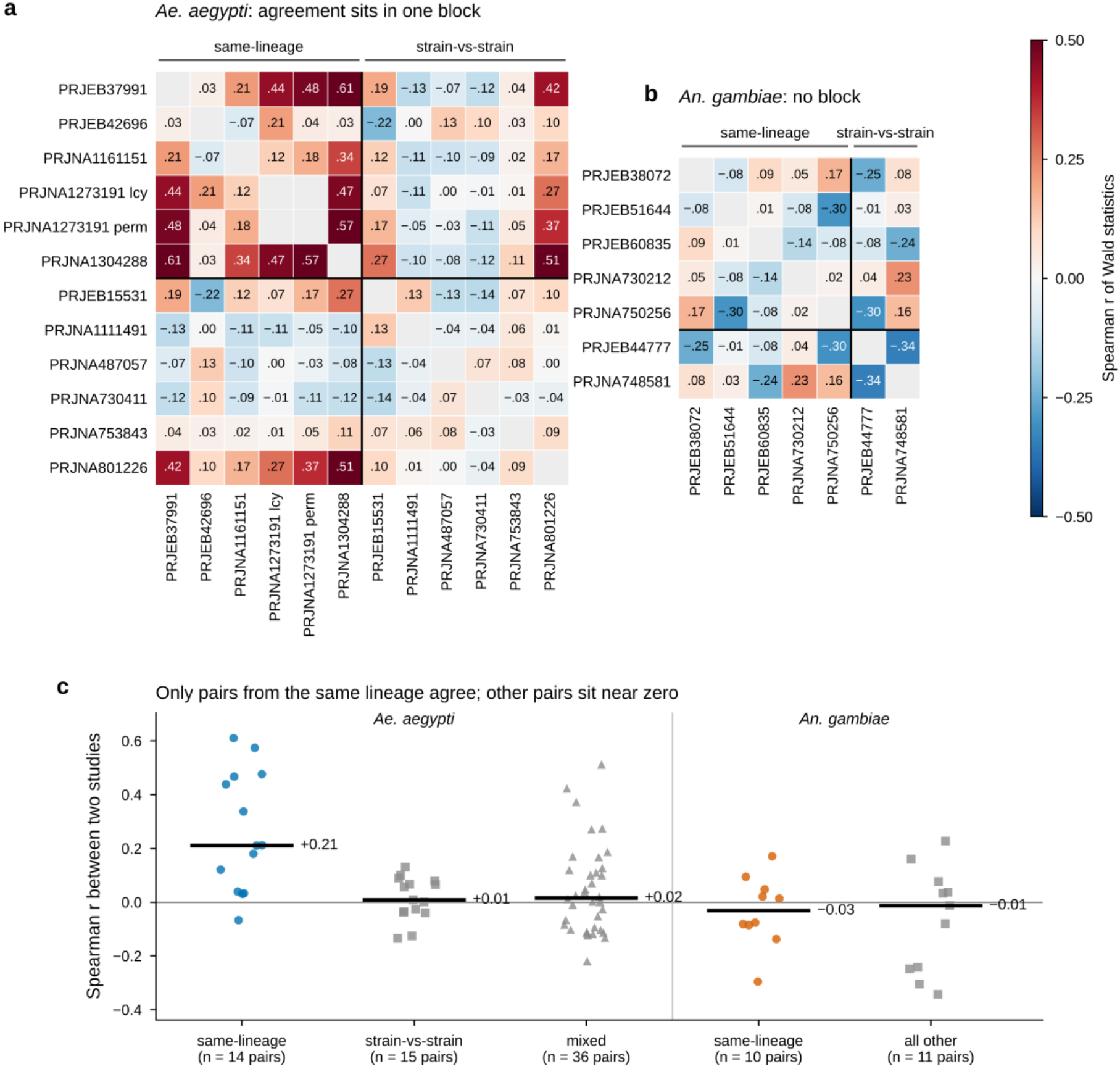
Agreement between independent RNA-seq studies of insecticide resistance. (a, b) Spearman correlation of per-gene Wald statistics between each pair of studies in *Ae. aegypti* (12 contrasts) and *An. gambiae* (7 studies), ordered by design (same-lineage first; black lines separate the designs). Grey cells are the diagonal and the two contrasts of PRJNA1273191, which come from one study and are never compared. The two *An. gambiae* studies at the bottom (PRJEB44777, PRJNA748581) were labelled strain-vs-strain after earlier results were seen. (c) Each point is one pair of studies and the bar is the median. Pairs are grouped by the design of both studies; for *An. gambiae*, the 10 pairs in which both studies are same-lineage are shown beside the 11 other pairs. Design labels in *Ae. aegypti* were set after the first heatmap was seen, so panel c is exploratory.

The result is robust. Thinning all samples to equal depth changed median agreement from 0.186 to 0.188 in same-lineage *Ae. aegypti* pairs, from 0.043 to 0.045 in strain-vs-strain pairs and from −0.018 to −0.023 in *An. gambiae*. Regressing out the dependence of each statistic on expression level changed the strongest *Ae. aegypti* block from 0.474 to 0.467, and the within-study correlation between the statistic and expression level was small (absolute rho below 0.13).

The only strong agreement is a block of four *Ae. aegypti* studies (PRJNA801226, PRJNA1273191, PRJEB37991, PRJNA1304288) at r of about 0.4 to 0.6. Several of these studies also sequenced resistant samples more deeply than comparison samples, so this block is interpreted with caution.

## Studies pick out the same genes but disagree on their direction

A genome-wide correlation could be diluted by the many genes that do not change. It is not: restricted to genes significant in either study, median r is +0.051 in *Ae. aegypti* and −0.011 in *An. gambiae*. Yet the most strongly changed genes are shared more often than chance allows. Of the 200 genes with the largest statistics in each study, a median of 11 are shared between *Ae. aegypti* studies against 4.4 expected (2.5-fold), and 10 against 5.0 in *An. gambiae* (2.1-fold); the overlap exceeds chance in 88% and 86% of pairs.

The direction of these shared changes, however, is close to random. Among pairs with at least 10 genes significant in both studies, the median fraction changing in the same direction is 0.52 in *Ae. aegypti* (52 pairs) and 0.38 in *An. gambiae* (15 pairs). In *Ae. aegypti*, 18 pairs agree in direction more often than a coin flip (binomial p < 0.05) and 11 disagree more often; in *An. gambiae*, 4 agree and 8 disagree. The same genes respond across studies, but not in the same way (Fig. 3; per-pair values in Table S1).

**Fig. 3.**
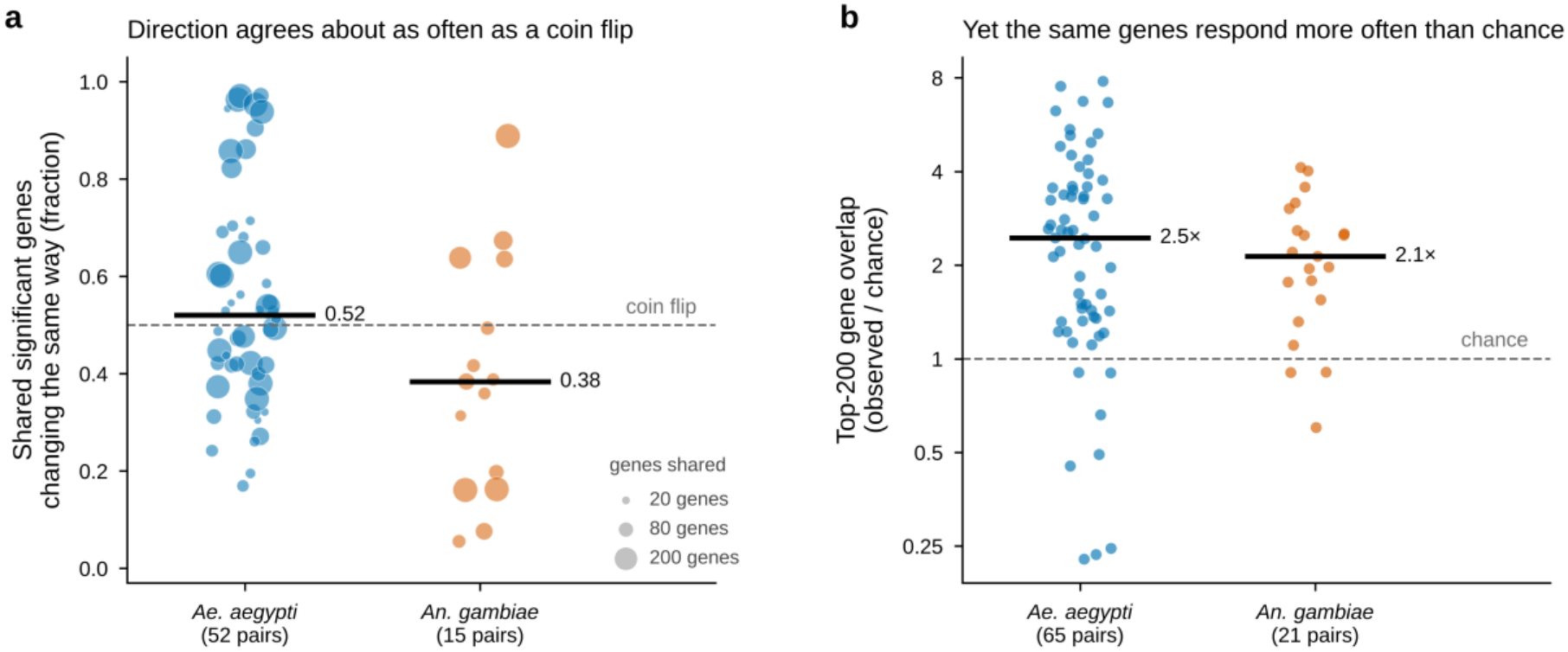
Studies pick out the same genes but disagree on their direction. (a) For each pair of independent studies with at least 10 genes significant in both, the fraction of those genes changing in the same direction (point size proportional to the number of shared genes); bars are medians and the dashed line is 0.5. (b) Overlap of each study’s 200 genes with the largest absolute Wald statistic, divided by the overlap expected by chance, for all 65 *Ae. aegypti* and 21 *An. gambiae* pairs; the dashed line is 1.

## Precision does not explain agreement; shared design explains part of it

Three study-level explanations were tested by permuting each attribute across studies. Neither the precision of the weaker study in a pair (median standard error of the log fold change; *Ae. aegypti* p = 0.56, *An. gambiae* p = 0.91) nor signal strength (p = 0.29 and 0.20) predicts agreement. Shared design does, in part: *Ae. aegypti* pairs with the same design agree more than mixed pairs (difference +0.086 in mean r, permutation p = 0.029; Fig. 2c; Table 4). The design effect comes entirely from same-lineage studies agreeing with one another (median r +0.21); strain-vs-strain studies do not agree with each other (+0.01). In *An. gambiae* the test is not possible once the two ambiguously labelled studies are excluded, and coding them as strain-vs-strain shows no effect (−0.025, p = 0.71). Because the *Ae. aegypti* design labels were assigned after the first heatmap was seen, we treat this result as exploratory and tested its implications out of sample (next section).

**Table 4.** Median agreement between studies (Spearman r of Wald statistics) by the design of both studies in a pair.

| **Pair type** | **Pairs** | **Median r** |
|---|---|---|
| *Ae. aegypti*, both same-lineage | 14 | +0.211 |
| *Ae. aegypti*, both strain-vs-strain | 15 | +0.009 |
| *Ae. aegypti*, mixed | 36 | +0.016 |
| *An. gambiae*, both same-lineage | 10 | −0.031 |

## Out-of-sample tests reject design-based explanations

The discovery data suggested a design-specific P450 response: in *Ae. aegypti* the median P450 shift (median log fold change of P450 genes minus that of all genes) was +0.23 in strain-vs-strain studies and −0.28 in same-lineage studies (permutation p = 0.015, exploratory). Predictions 1 and 2 stated that this pattern would recur in the confirmation set. It did not (Fig. 4a; Table 5).

**Fig. 4.**
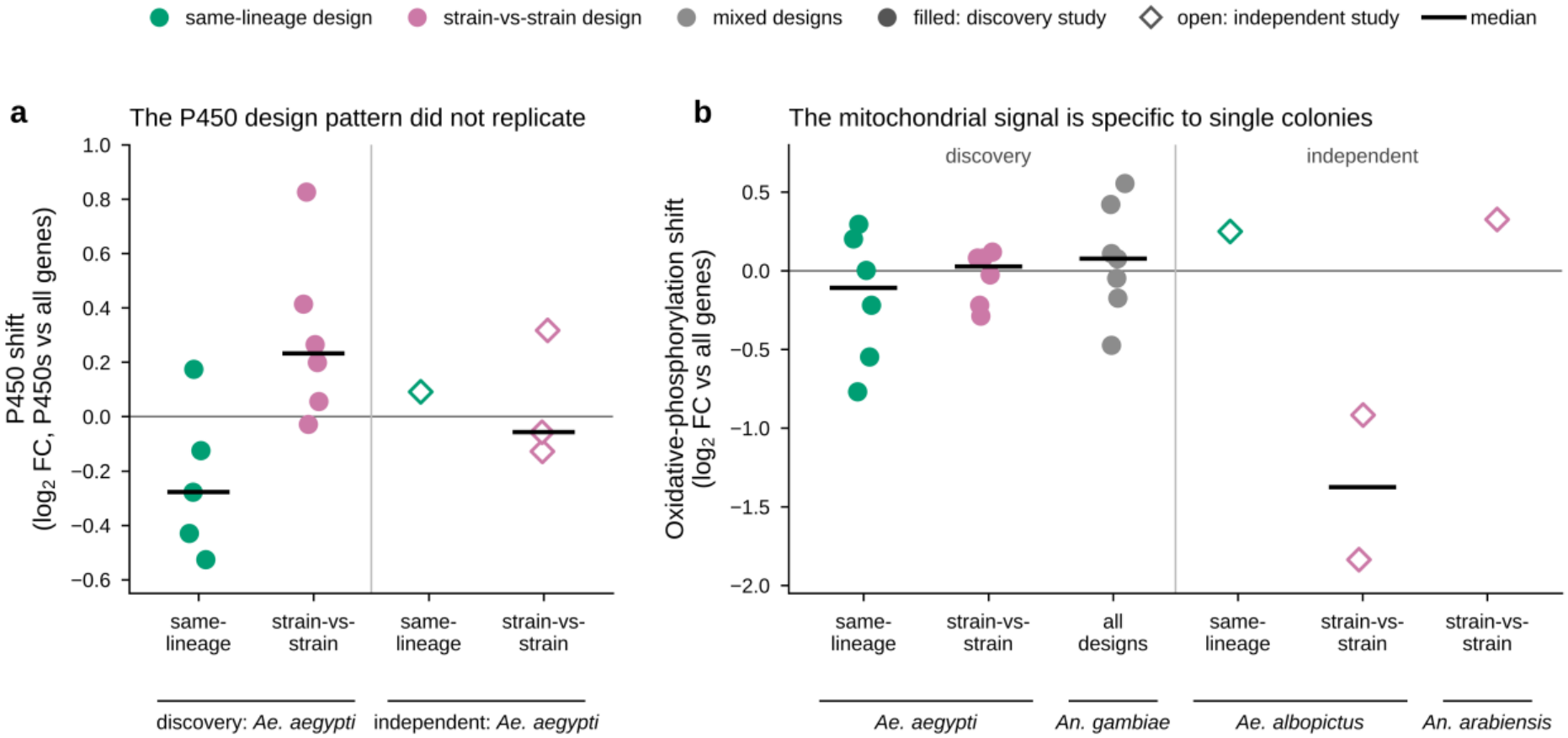
Hypotheses from the discovery set did not replicate. (a) P450 shift (median log2 fold change of P450 genes minus that of all genes) in the 11 *Ae. aegypti* discovery studies by design (filled circles) and in the four independent contrasts (open diamonds). The prediction was a positive shift in independent strain-vs-strain contrasts and none in the same-lineage contrast. (b) Oxidative-phosphorylation shift in the discovery studies (*Ae. aegypti* by design, with the two PRJNA1273191 contrasts shown separately; *An. gambiae*, all seven studies) and in the independent contrasts (*Ae. albopictus*, open diamonds; *An. arabiensis*, open diamond). Bars are medians. Green, same-lineage; pink, strain-vs-strain; grey, *An. gambiae*.

**Table 5.** Enzyme-family shifts in the four independent contrasts. A shift is the median log2 fold change of the family minus that of all genes; other families are listed where a test against random gene sets of the same size gave p < 0.05.

| **Contrast** | **P450 shift** | **Other families (random-gene-set p < 0.05)** |
|---|---|---|
| *An. arabiensis* PRJNA495342, resistant field populations vs lab strains | +0.32 | UGT +0.82, GST +0.42, ABC +0.48, cuticle +1.37 |
| *Ae. albopictus* PRJNA1571630, resistant colonies vs lab colony | −0.13 | none up |
| *Ae. albopictus* PRJNA898349, malathion-resistant vs Sebring colony | −0.06 | none up |
| *Ae. albopictus* PRJNA898349, malathion-resistant vs malathion-susceptible (same lineage) | +0.09 | UGT +0.34, GST +0.18, cuticle +0.52 |

Only one of the three independent strain-vs-strain contrasts shifted P450 genes upward, and the same-lineage contrast shifted them slightly upward as well, so predictions 1 and 2 both failed (see Pre-specified predictions). Cuticle shifts of −3.0 and −3.5 in the two *Ae. albopictus* strain-vs-strain contrasts are driven by a handful of genes and are not interpreted. The two *Ae. albopictus* strain-vs-strain contrasts, from different countries and laboratories, agree with each other (r = +0.458 over 10,764 genes), and neither agrees with the same-lineage contrast (r = −0.189 for PRJNA1571630). Genes shifted strongly in the same direction in both strain-vs-strain contrasts (absolute statistic above 3) number 286 up and 414 down, against 111 and 150 expected by chance; only 0 and 6 of them reach that level in the same-lineage contrast. The top shared genes are mitochondrial respiratory-chain and Krebs-cycle enzymes (ATP synthase, NADH dehydrogenase, cytochrome b-c1, succinate dehydrogenase, isocitrate dehydrogenase), all lower in the field-derived mosquitoes than in the laboratory colony.

This mitochondrial signal does not generalise. It was predicted to be negative in *An. arabiensis* (observed +0.33) and lower in *Ae. aegypti* strain-vs-strain than in same-lineage studies (difference +0.13, permutation p = 0.50). Across *Ae. aegypti* and *An. gambiae* studies its shift ranges from −0.77 to +0.56 under both designs. It is therefore specific to the two *Ae. albopictus* colonies, not a general laboratory-versus-field signature (Fig. 4b). Finally, genes named P450 9f2 in the new species (the *aegypti* recurrent core) moved upward in only 2 of 4 contrasts (medians −0.03, +0.19, −0.05, +0.26), against a predicted minimum of 3 of 4. This test matches annotation names, not true orthologs, so it is a weak test.

## Discussion

This cross-study meta-analysis separates a small reproducible core of the resistance transcriptome from a much larger study-specific remainder. In *Ae. aegypti*, 28 genes are significant in the same direction in at least 5 of 11 independent studies, about eight times the chance expectation. Their most prominent members are four tandem CYP9 P450 paralogs, one of which corresponds to the pyrethroid-metabolising CYP9J26, together with a CYP6 gene; to our knowledge, this is the most consistently recurring transcriptomic signal of resistance reported for the species. Beyond that core, gene-level results barely agree: median between-study correlations are +0.04 in *Ae. aegypti* and −0.01 in *An. gambiae*, and both 95% intervals include zero. This is not measurement noise in the usual sense. The studies reproduce themselves (median reliability ceiling about 0.6), correcting for that ceiling raises the medians only to +0.08 and −0.03, and neither precision nor signal strength predicts which pairs agree. Equal-depth thinning, adjustment for expression level, library-quality checks and restriction to significant genes all leave the result unchanged.

The P450s in the core are not arbitrary. CYP9J enzymes are among the P450s most often linked to pyrethroid resistance in *Ae. aegypti*: CYP9J26 and CYP9J28 are over-expressed in pyrethroid-resistant strains, over-expression of CYP9J26 is due in part to gene amplification (Bariami et al., 2012), and CYP9J24, CYP9J26, CYP9J28 and CYP9J32 metabolise pyrethroids *in vitro* (Stevenson et al., 2012). An unbiased count across 11 independent studies, using no prior gene list, places this cluster among the most recurrent genes in the transcriptome. That is independent support for its role in resistance, and it shows that recurrence can recover genuine resistance loci from heterogeneous data. Gene amplification at the cluster (Bariami et al., 2012) could also explain why its expression shift is large in some strains and absent in others, which genotyping of the same samples could test.

These results complement the *Anopheles* meta-analyses (Ingham et al., 2018; Nagi & Ingham, 2025). Nagi and Ingham counted how many experiments over-expressed each gene and found strong convergence on a short list, mostly in field populations compared with a susceptible strain (Nagi & Ingham, 2025). We asked a different question, how closely whole studies agree across the transcriptome and why, and the two answers fit together: a handful of recurrent genes can sit inside transcriptomes that otherwise disagree. *Ae. aegypti* shows exactly this, with a 28-gene core at about eight times the chance expectation and near-zero overall agreement. The *An. gambiae* set analysed here, seven studies of which five are same-lineage selection experiments, shows recurrence at chance level; because the annotation used here names most genes by locus, Nagi and Ingham’s top genes could not be mapped onto it directly. The one field-versus-laboratory *Anopheles* study in the confirmation set (*An. arabiensis*, PRJNA495342) does show broad up-regulation of P450, UGT, GST and ABC genes, the pattern they describe. Convergence on a few genes is therefore real in some settings, but it is a small part of what each study reports.

Two qualifications apply to the core. First, part of its recurrence comes from a block of four correlated *Ae. aegypti* studies (Fig. 1c), so a gene can reach five studies partly because those studies resemble each other. Second, the CYP9 copies are not up everywhere: they rise in most strain-vs-strain studies but fall in some same-lineage selection experiments. The core is therefore best read as a ranked list of the strongest candidates for functional tests, rather than as a validated resistance signature.

Three ready explanations for the disagreement do not hold. Noise within studies is too small: most studies reproduce themselves, and correcting for reliability moves the median only from +0.04 to +0.08 in *Ae. aegypti* and from −0.01 to −0.03 in *An. gambiae*. Precision does not matter: pairs of well-measured studies are no more likely to agree (permutation p = 0.56 and 0.91). Nor does signal strength (p = 0.29 and 0.20). Even the strongest block of agreement, four *Ae. aegypti* studies at r of about 0.4 to 0.6, includes studies in which resistant samples were sequenced more deeply than comparison samples. What remains are differences in biology, design and laboratory conditions between studies, which the present data cannot partition further.

Nor is the disagreement an artefact of averaging over unchanged genes. Studies share two to two-and-a-half times more of their most strongly changed genes than expected, yet those genes change in the same direction no more often than a coin flip in *Ae. aegypti*, and more often in opposite directions in *An. gambiae*. This pattern fits a set of labile, condition-responsive genes (stress, metabolism, reproduction, rearing) that move in many experiments, rather than a shared resistance mechanism. It also means that a gene should not be counted as replicated because it appears on two lists: without its direction, list overlap overstates agreement.

## Design is a hypothesis, not a finding

The comparator design was tested as an explanation for the disagreement. In *Ae. aegypti*, same-lineage studies agree with each other far more than other pairs do (median r +0.21 against +0.01), and the P450 shift differs between designs (+0.23 in strain-vs-strain, −0.28 in same-lineage studies). Both observations were exploratory, and neither held in independent data. The P450 shift was positive in only one of three strain-vs-strain contrasts, the oxidative-phosphorylation shift did not repeat, and genes named P450 9f2 moved up in two of four contrasts, against a prediction of at least three. We report the failed predictions because they matter most to anyone tempted to adjust for design: a pattern found in a dozen studies can vanish in the next three.

The *Ae. albopictus* result is a caution in itself. Two strain-vs-strain contrasts from different countries and laboratories agree at r = 0.46, and the genes they share are respiratory-chain and Krebs-cycle enzymes, lower in the field-derived mosquitoes than in the laboratory colony. That is unlikely to be a resistance mechanism. It shows how a difference between colony and field mosquitoes can look like a replicated finding, and that the same set of genes moves in both directions in other studies. Any claim of convergence between strain-vs-strain studies needs a control for colony and rearing effects.

Several explanations remain that these data cannot separate. Small groups give unstable results (Schurch et al., 2016; Baccarella et al., 2018; Degen & Medo, 2025), and most studies here had three to eight samples per group. Heterogeneity between samples limits generalisation even when groups are larger (Cui et al., 2021). Batch effects are pervasive in high-throughput data and are rarely removed completely (Leek et al., 2010; Nygaard et al., 2016). Different insecticides, doses and exposure histories select different mechanisms. Strain-vs-strain designs add genetic background. Age, sex, tissue, blood-feeding state and rearing conditions shift expression and are rarely matched. Seven of the 18 discovery studies show differences in mapping rate or depth between resistant and comparison samples. Finally, resistance often depends on mutations or copy-number changes that RNA-seq measures only indirectly (Lucas et al., 2019).

## Implications

The results have three practical implications. First, for vector-control research, the CYP9J cluster and the CYP6 gene in the core are the strongest transcriptomic candidates for functional validation and for diagnostic panels of metabolic resistance in *Ae. aegypti* (Stevenson et al., 2012); a gene reported by a single RNA-seq study should be treated as a hypothesis until it recurs, in the same direction, elsewhere. Second, for authors of resistance studies: state the comparator design explicitly; where possible include both a same-lineage and a susceptible-strain comparison; use more than three replicates per group; match age, sex, tissue and rearing; and test top genes in an independent population before calling them resistance genes. Third, for meta-analyses: report between-study agreement and direction alongside lists of recurrent genes, because lists alone hide how little of the transcriptome replicates. Reprocessing every study from raw reads with one pipeline, as here, removes differences in analysis choices (Conesa et al., 2016) and is possible because the reads are public (Leinonen et al., 2011); open code, sample sheets and result tables, in line with the FAIR principles, make such re-analysis routine (Sandve et al., 2013; Wilkinson et al., 2016).

## Strengths and limitations

The main strengths of this study are uniform reprocessing of all 21 studies from raw reads, calibration of between-study agreement against each study’s own reliability, and out-of-sample testing of predictions fixed in advance, with every outcome reported. The central results were robust to equal-depth thinning, adjustment for expression level and removal of a duplicated study.

Several limitations should be considered. First, the discovery set is modest (11 *Ae. aegypti* and 7 *An. gambiae* studies), so design comparisons rest on five or six studies per group, and design labels were partly assigned after the first results were seen; these analyses are therefore exploratory. Second, reads were capped at 3 to 8 million pairs per run, although equalising depth left agreement unchanged. Third, cross-species comparisons rely on annotation names rather than orthology, and only one of the four CYP9 core genes (GeneID 5564749) has been matched directly to CYP9J26. Fourth, no gene was validated experimentally, genotype and copy-number data were not used, and studies sharing a susceptible reference strain or laboratory were not identified.

## Conclusion

This cross-study meta-analysis of 21 public RNA-seq studies shows that insecticide resistance transcriptomes of *Aedes* and *Anopheles* mosquitoes contain a small reproducible core within a large study-specific remainder. In *Ae. aegypti*, the 28-gene core includes a tandem CYP9 P450 cluster that contains the pyrethroid-metabolising CYP9J26, recovered without any prior gene list. Most other gene-level signal differs between studies far more than their own noise allows, and design-based explanations suggested by the discovery data failed in independent studies of two further species. Candidate resistance genes should therefore be prioritised by recurrence and consistent direction across independent studies, and the CYP9J cluster is the first priority for functional validation in *Ae. aegypti*.

## Experimental procedures

RNA-seq data sets on insecticide resistant mosquitoes previously published by other scientists were re-analysed using a common pipeline, combined via meta-analysis and recurrence of genes, and compared to see if their results match. All analyses were performed in Google Colab using the software listed below.

## Study selection

NCBI Sequence Read Archive (Leinonen et al., 2011) was examined for RNA-seq studies that compared insecticide-resistant with susceptible or unexposed mosquito populations. The discovery set was composed of 18 independent studies, 11 of which studied *Aedes aegypti*, and 7 studied *Anopheles gambiae*. The confirmation set comprised 3 studies of two additional species, namely *Ae. albopictus* (PRJNA1571630, PRJNA898349) and *An. arabiensis* (PRJNA495342) with 49 samples from 69 sequencing runs. PRJNA727849 was dropped due to being a duplicate of PRJEB42696 (Spearman r = 0.99 for their statistics; no common runs), and PRJNA1301945 was excluded because 30 of its 32 samples failed the quality check, leaving no comparison group. *Culex pipiens* was not examined further (PRJNA851066). Two runs were not available and therefore were excluded; each group had at least 3 replicates.

## Study design labels

Each contrast was assigned either same-lineage (resistant and comparison mosquitoes belonging to one population/lineage, such as survivors exposed to selection vs unexposed mosquitoes or selected line vs unselected line) or strain-vs-strain (different strains/populations). Some contrasts were assigned after the initial agreement results had been seen; therefore, all design analyses are exploratory. PRJEB44777 and PRJNA748581 (*Anopheles*) were assigned as strain-vs-strain for sensitivity analysis only.

## Read processing and quantification

Reads were obtained from ENA, or from NCBI with fastq-dump where ENA failed. To keep computation feasible, the first reads of each run were retained up to a fixed cap: 8 million read pairs for the first 38 runs of the first discovery batch, 5 million for its remaining 81 runs, and 3 million for the later discovery batch and the confirmation set. Reads were trimmed with fastp (Chen et al., 2018) using default settings and quantified with Salmon 1.10.0 (Patro et al., 2017) (-l A, k = 31, no decoys) against the RefSeq transcriptomes of *Ae. aegypti* (GCF_002204515.2) (Matthews et al., 2018), *An. gambiae* (GCF_943734735.2) (Holt et al., 2002), *Ae. albopictus* (GCF_035046485.1) (Palatini et al., 2020) and *An. arabiensis* (GCF_016920715.1). Transcript counts were summed to NCBI GeneID, because aggregating transcript-level estimates to the gene improves gene-level inference (Soneson et al., 2015). Runs from one BioSample were summed into one sample. Where a study registered several BioSamples for one biological replicate (PRJNA801226 and PRJNA1273191, identified from the BioSample replicate attribute), these were also summed; in PRJEB15531, where two pools share one BioSample, each run was kept as a separate sample. Sample numbers in Table 1 count these units. Samples with less than 30% of reads mapped and fewer than 1 million counts were excluded.

## Differential expression

Differential expression was tested separately within each study with PyDESeq2 0.7.0 (Muzellec et al., 2023), a Python implementation of DESeq2 (Love et al., 2014), comparing resistant (selected or surviving) samples with their comparison group. Population was included as a covariate where a study contained several populations. Genes were retained if they had at least 10 counts in at least max(2, smallest group size) samples. The Wald statistic is used throughout, with Benjamini-Hochberg adjusted p-values.

## Agreement between studies

The concordance among the pairs of independent experiments was quantified as the Spearman correlation of Wald statistics across the common genes; no pairwise comparisons included contrasts from the same BioProject. In order to distinguish between random variation and true discordance, the split-half reliability of each experiment (Spearman-Brown adjusted) was calculated, and the correlation coefficient was subsequently divided by the square root of the product of the two reliability values. The influence of depth, expression level, and library quality on concordance was quantified via binomial thinning of the reads to match depth, mean expression regression, and resistant-comparison sample contrasts, respectively. Whether concordance results from precision (median standard error of the log fold change), signal strength, or common design was explored via permutation of these factors among the studies (5,000 permutations). A 95% confidence interval for the median concordance for each of the two species was computed through bootstrapping (sampling with replacement of 5,000 replicates, with pairing from the bootstrap samples). Robustness was examined by repeating the correlation for genes that were significant (adjusted p-value < 0.05) in at least one of the two studies; by comparing, among genes significant in both studies, the proportion showing the same direction of change against 0.5 (binomial test; pairs with at least 10 such genes), and by testing the overlap between the 200 genes with highest statistics in each study against random expectation (200 × 200 / common number of genes).

## Meta-analysis and recurrence

The log fold changes were aggregated by meta-analysis using the random-effects model with the DerSimonian-Laird estimator (DerSimonian & Laird, 1986) and its conservative modification, the Hartung-Knapp approach (Hartung & Knapp, 2001) that provides near-nominal error rates when few studies are pooled (IntHout et al., 2014), after which multiple testing was adjusted for using the Benjamini-Hochberg procedure (Benjamini & Hochberg, 1995). The heterogeneity was estimated using the index I² (Higgins et al., 2003). A gene was pooled if it appeared in all but at most one study. First, the two contrasts of PRJNA1273191, coming from one lab and one population, were aggregated into one by the fixed-effect (inverse-variance) pooling and thus 11 independent studies on *Ae. aegypti* were obtained. Next, for each gene, the number of studies in which it was significant with the same sign was counted and compared against 300 shuffled sets of gene names within each study. This null preserves each study’s number of significant genes but ignores gene-specific detectability, so the resulting ratios are upper bounds.

## Enzyme-family tests

Families were determined by matching the RefSeq product names of genes (cytochrome P450, UGT, GST, esterase, ABC transporter, cuticle, and oxidative phosphorylation genes characterised prior to making predictions about the set). The change in a family is the median log fold change of the genes in the family less the median of all genes. Design comparisons were done by permutations of design labels between studies, and contrasts were tested relative to random sets of the same number of genes.

## Pre-stated predictions

Five predictions were written down before the relevant confirmation or out-of-sample data were analysed. All are listed, with outcomes, under Pre-specified predictions at the end of the Experimental procedures.

## Software

Python 3 with pandas, SciPy, scikit-learn, Biopython and PyDESeq2 0.7.0; fastp; Salmon 1.10.0; SRA Toolkit. Code, sample sheets and result tables are available at https://doi.org/10.5281/zenodo.25430220.

## Pre-specified predictions

Five predictions were made prior to the availability of data to evaluate them (19–20 December 2026). The record is not pre-registration since no such record has been put online. None of the predictions held. The P450 shift was positive in only one out of three strain-vs-strain confirmation tests (*An. arabiensis* +0.32; Ae. albopictus −0.13 and −0.06), as well as in the same-lineage test of PRJNA898349 (+0.09). The oxidative-phosphorylation shift was positive instead of being negative in *An. arabiensis* (+0.33); it was also not lower in strain-vs-strain study compared to the same-lineage studies for *Ae. aegypti* (difference +0.13, permutation p = 0.50). Genes labelled as P450 9f2 had higher expression levels in two out of four new contrasts, not three as predicted (medians −0.03, +0.19, −0.05 and +0.26).

## Exploratory analyses

All the design labels for *Ae. aegypti* and *Anopheles* studies, the P450 design difference in the discovery set (permutation p = 0.015), as well as the shared mitochondrial signal in *Ae. albopictus* and the recurrent *Ae. aegypti* core were identified post hoc once the corresponding data were observed and thus represent an exploratory approach. The 95% interval for the median agreement and the gene-wise analysis for significant genes were conducted post hoc as robustness checks.

## Protocol deviations and corrections

One duplicate study (PRJNA727849) and one study that did not pass quality control (PRJNA1301945) have been removed and their respective analyses re-run. A gene level Mann-Whitney test (p = 4e-9) has been replaced with study level permutation test, as the former assumed independence among genes. The column alignment problem in combining the two sub-contrasts of PRJNA1273191 has been fixed, and all analyses depending on it re-run. After the fix, recurrence rate has stayed the same (8.2–8.3 times expected by chance), core has grown from 15 to 28 genes, and Hartung-Knapp meta-analysis found no gene.

## Data availability

All sequencing data are public. BioProject accessions are given in Table 1. Sample sheets, analysis code (Google Colab notebook) and all result tables, including the per-study differential-expression tables, are deposited in Zenodo at https://doi.org/10.5281/zenodo.25430220 under a CC BY 4.0 licence (Anjum & Khan, 2026).

## Ethics

This study re-analysed publicly available sequencing data. It involved no new work with animals or human participants.

## Author contributions

(CRediT) Hadia Anjum: Conceptualization, Data curation, Formal analysis, Investigation, Methodology, Software, Visualization, Writing – original draft. Muhammad Ahmar Khan: Supervision, Writing – review & editing. Both authors read and approved the final manuscript.

## Supporting information

Table S1: per-pair agreement, direction of shared significant genes and top-200 overlap for all 86 study pairs. Run and BioSample accessions, group labels and design labels for every sample, and the per-contrast differential-expression tables, are in the Zenodo deposit (Anjum & Khan, 2026).

## Use of AI tools

An AI assistant (Claude, Anthropic) was used to help debug the Python analysis code. It was not used to generate data. All analyses were run by the authors on public data and the authors take full responsibility for the content.

## Acknowledgements

We thank the authors of the original studies for depositing their raw sequencing reads in public archives. This research received no specific grant from any funding agency in the public, commercial or not-for-profit sectors.

## References

1. Anjum, H. & Khan, M.A. (2026) Code and data for: Cross-study meta-analysis of 21 RNA-seq datasets identifies a small recurrent gene core, including CYP9 cytochrome P450s, within largely study-specific insecticide resistance transcriptomes of *Aedes* and *Anopheles* mosquitoes [Dataset]. Zenodo. Available from: 10.5281/zenodo.25430220

2. Baccarella, A., Williams, C.R., Parrish, J.Z. & Kim, C.C. (2018) Empirical assessment of the impact of sample number and read depth on RNA-Seq analysis workflow performance. BMC Bioinformatics, 19, 423. Available from: 10.1186/s12859-018-2445-2

3. Baker, M. (2016) 1,500 scientists lift the lid on reproducibility. Nature, 533, 452–454. Available from: 10.1038/533452a

4. Bariami, V., Jones, C.M., Poupardin, R., Vontas, J. & Ranson, H. (2012) Gene amplification, ABC transporters and cytochrome P450s: unraveling the molecular basis of pyrethroid resistance in the dengue vector, Aedes aegypti. PLoS Neglected Tropical Diseases, 6, e1692. Available from: 10.1371/journal.pntd.0001692

5. Benjamini, Y. & Hochberg, Y. (1995) Controlling the false discovery rate: a practical and powerful approach to multiple testing. Journal of the Royal Statistical Society: Series B (Methodological), 57, 289–300. Available from: 10.1111/j.2517-6161.1995.tb02031.x

6. Bhatt, S., Gething, P.W., Brady, O.J., Messina, J.P., Farlow, A.W., Moyes, C.L. et al. (2013) The global distribution and burden of dengue. Nature, 496, 504–507. Available from: 10.1038/nature12060

7. Bhatt, S., Weiss, D.J., Cameron, E., Bisanzio, D., Mappin, B., Dalrymple, U. et al. (2015) The effect of malaria control on *Plasmodium falciparum* in Africa between 2000 and 2015. Nature, 526, 207–211. Available from: 10.1038/nature15535

8. Botvinik-Nezer, R., Holzmeister, F., Camerer, C.F., Dreber, A., Huber, J., Johannesson, M. et al. (2020) Variability in the analysis of a single neuroimaging dataset by many teams. Nature, 582, 84–88. Available from: 10.1038/s41586-020-2314-9

9. Chen, S., Zhou, Y., Chen, Y. & Gu, J. (2018) fastp: an ultra-fast all-in-one FASTQ preprocessor. Bioinformatics, 34, i884–i890. Available from: 10.1093/bioinformatics/bty560

10. Conesa, A., Madrigal, P., Tarazona, S., Gomez-Cabrero, D., Cervera, A., McPherson, A. et al. (2016) A survey of best practices for RNA-seq data analysis. Genome Biology, 17, 13. Available from: 10.1186/s13059-016-0881-8

11. Cui, W., Xue, H., Wei, L., Jin, J., Tian, X. & Wang, Q. (2021) High heterogeneity undermines generalization of differential expression results in RNA-Seq analysis. Human Genomics, 15, 7. Available from: 10.1186/s40246-021-00308-5

12. David, J.P., Ismail, H.M., Chandor-Proust, A. & Paine, M.J. (2013) Role of cytochrome P450s in insecticide resistance: impact on the control of mosquito-borne diseases and use of insecticides on Earth. Philosophical Transactions of the Royal Society B: Biological Sciences, 368, 20120429. Available from: 10.1098/rstb.2012.0429

13. Degen, P.M. & Medo, M. (2025) Replicability of bulk RNA-Seq differential expression and enrichment analysis results for small cohort sizes. PLoS Computational Biology, 21, e1011630. Available from: 10.1371/journal.pcbi.1011630

14. DerSimonian, R. & Laird, N. (1986) Meta-analysis in clinical trials. Controlled Clinical Trials, 7, 177–188. Available from: 10.1016/0197-2456(86)90046-2

15. Dusfour, I., Vontas, J., David, J.P., Weetman, D., Fonseca, D.M., Corbel, V. et al. (2019) Management of insecticide resistance in the major *Aedes* vectors of arboviruses: advances and challenges. PLoS Neglected Tropical Diseases, 13, e0007615. Available from: 10.1371/journal.pntd.0007615

16. Edi, C.V., Djogbénou, L., Jenkins, A.M., Regna, K., Muskavitch, M.A., Poupardin, R. et al. (2014) CYP6 P450 enzymes and ACE-1 duplication produce extreme and multiple insecticide resistance in the malaria mosquito *Anopheles gambiae*. PLoS Genetics, 10, e1004236. Available from: 10.1371/journal.pgen.1004236

17. Faucon, F., Dusfour, I., Gaude, T., Navratil, V., Boyer, F., Chandre, F. et al. (2015) Identifying genomic changes associated with insecticide resistance in the dengue mosquito *Aedes aegypti* by deep targeted sequencing. Genome Research, 25, 1347– 1359. Available from: 10.1101/gr.189225.115

18. Hartung, J. & Knapp, G. (2001) On tests of the overall treatment effect in meta-analysis with normally distributed responses. Statistics in Medicine, 20, 1771–1782. Available from: 10.1002/sim.791

19. Hemingway, J., Ranson, H., Magill, A., Kolaczinski, J., Fornadel, C., Gimnig, J. et al. (2016) Averting a malaria disaster: will insecticide resistance derail malaria control? Lancet, 387, 1785–1788. Available from: 10.1016/S0140-6736(15)00417-1

20. Higgins, J.P.T., Thompson, S.G., Deeks, J.J. & Altman, D.G. (2003) Measuring inconsistency in meta-analyses. BMJ, 327, 557–560. Available from: 10.1136/bmj.327.7414.557

21. Holt, R.A., Subramanian, G.M., Halpern, A., Sutton, G.G., Charlab, R., Nusskern, D.R. et al. (2002) The genome sequence of the malaria mosquito *Anopheles gambiae*. Science, 298, 129–149. Available from: 10.1126/science.1076181

22. Ingham, V.A., Wagstaff, S. & Ranson, H. (2018) Transcriptomic meta-signatures identified in *Anopheles gambiae* populations reveal previously undetected insecticide resistance mechanisms. Nature Communications, 9, 5282. Available from: 10.1038/s41467-018-07615-x

23. Ingham, V.A., Anthousi, A., Douris, V., Harding, N.J., Lycett, G., Morris, M. et al. (2020) A sensory appendage protein protects malaria vectors from pyrethroids. Nature, 577, 376–380. Available from: 10.1038/s41586-019-1864-1

24. IntHout, J., Ioannidis, J.P.A. & Borm, G.F. (2014) The Hartung-Knapp-Sidik-Jonkman method for random effects meta-analysis is straightforward and considerably outperforms the standard DerSimonian-Laird method. BMC Medical Research Methodology, 14, 25. Available from: 10.1186/1471-2288-14-25

25. Ioannidis, J.P.A. (2005) Why most published research findings are false. PLoS Medicine, 2, e124. Available from: 10.1371/journal.pmed.0020124

26. Kasai, S., Komagata, O., Itokawa, K., Shono, T., Ng, L.C., Kobayashi, M. et al. (2014) Mechanisms of pyrethroid resistance in the dengue mosquito vector, *Aedes aegypti*: target site insensitivity, penetration, and metabolism. PLoS Neglected Tropical Diseases, 8, e2948. Available from: 10.1371/journal.pntd.0002948

27. Łabaj, P.P. & Kreil, D.P. (2016) Sensitivity, specificity, and reproducibility of RNA-Seq differential expression calls. Biology Direct, 11, 66. Available from: 10.1186/s13062-016-0169-7

28. Leek, J.T., Scharpf, R.B., Bravo, H.C., Simcha, D., Langmead, B., Johnson, W.E. et al. (2010) Tackling the widespread and critical impact of batch effects in high-throughput data. Nature Reviews Genetics, 11, 733–739. Available from: 10.1038/nrg2825

29. Leinonen, R., Sugawara, H., Shumway, M. et al. (2011) The Sequence Read Archive. Nucleic Acids Research, 39, D19–D21. Available from: 10.1093/nar/gkq1019

30. Liu, N. (2015) Insecticide resistance in mosquitoes: impact, mechanisms, and research directions. Annual Review of Entomology, 60, 537–559. Available from: 10.1146/annurev-ento-010814-020828

31. Love, M.I., Huber, W. & Anders, S. (2014) Moderated estimation of fold change and dispersion for RNA-seq data with DESeq2. Genome Biology, 15, 550. Available from: 10.1186/s13059-014-0550-8

32. Lucas, E.R., Miles, A., Harding, N.J., Clarkson, C.S., Lawniczak, M.K.N., Kwiatkowski, D.P. et al. (2019) Whole-genome sequencing reveals high complexity of copy number variation at insecticide resistance loci in malaria mosquitoes. Genome Research, 29, 1250–1261. Available from: 10.1101/gr.245795.118

33. Matthews, B.J., Dudchenko, O., Kingan, S.B., Koren, S., Antoshechkin, I., Crawford, J.E. et al. (2018) Improved reference genome of *Aedes aegypti* informs arbovirus vector control. Nature, 563, 501–507. Available from: 10.1038/s41586-018-0692-z

34. Mitchell, S.N., Stevenson, B.J., Müller, P., Wilding, C.S., Egyir-Yawson, A., Field, S.G. et al. (2012) Identification and validation of a gene causing cross-resistance between insecticide classes in *Anopheles gambiae* from Ghana. Proceedings of the National Academy of Sciences of the United States of America, 109, 6147–6152. Available from: 10.1073/pnas.1203452109

35. Moyes, C.L., Vontas, J., Martins, A.J., Ng, L.C., Koou, S.Y., Dusfour, I. et al. (2017) Contemporary status of insecticide resistance in the major *Aedes* vectors of arboviruses infecting humans. PLoS Neglected Tropical Diseases, 11, e0005625. Available from: 10.1371/journal.pntd.0005625

36. Muzellec, B., Teleńczuk, M., Cabeli, V. & Andreux, M. (2023) PyDESeq2: a Python package for bulk RNA-seq differential expression analysis. Bioinformatics, 39, btad547. Available from: 10.1093/bioinformatics/btad547

37. Nagi, S.C. & Ingham, V.A. (2025) A multi-omic meta-analysis reveals novel mechanisms of insecticide resistance in malaria vectors. Communications Biology, 8, 790. Available from: 10.1038/s42003-025-08221-6

38. Nygaard, V., Rødland, E.A. & Hovig, E. (2016) Methods that remove batch effects while retaining group differences may lead to exaggerated confidence in downstream analyses. Biostatistics, 17, 29–39. Available from: 10.1093/biostatistics/kxv027

39. Open Science Collaboration (2015) Estimating the reproducibility of psychological science. Science, 349, aac4716. Available from: 10.1126/science.aac4716

40. Palatini, U., Masri, R.A., Cosme, L.V., Koren, S., Thibaud-Nissen, F., Biedler, J.K. et al. (2020) Improved reference genome of the arboviral vector Aedes albopictus. Genome Biology, 21, 215. Available from: 10.1186/s13059-020-02141-w

41. Patro, R., Duggal, G., Love, M.I., Irizarry, R.A. & Kingsford, C. (2017) Salmon provides fast and bias-aware quantification of transcript expression. Nature Methods, 14, 417–419. Available from: 10.1038/nmeth.4197

42. Ramasamy, A., Mondry, A., Holmes, C.C. & Altman, D.G. (2008) Key issues in conducting a meta-analysis of gene expression microarray datasets. PLoS Medicine, 5, e184. Available from: 10.1371/journal.pmed.0050184

43. Ranson, H. & Lissenden, N. (2016) Insecticide resistance in African *Anopheles* mosquitoes: a worsening situation that needs urgent action to maintain malaria control. Trends in Parasitology, 32, 187–196. Available from: 10.1016/j.pt.2015.11.010

44. Sandve, G.K., Nekrutenko, A., Taylor, J. & Hovig, E. (2013) Ten simple rules for reproducible computational research. PLoS Computational Biology, 9, e1003285. Available from: 10.1371/journal.pcbi.1003285

45. Schurch, N.J., Schofield, P., Gierliński, M., Cole, C., Sherstnev, A., Singh, V. et al. (2016) How many biological replicates are needed in an RNA-seq experiment and which differential expression tool should you use? RNA, 22, 839–851. Available from: 10.1261/rna.053959.115

46. SEQC/MAQC-III Consortium (2014) A comprehensive assessment of RNA-seq accuracy, reproducibility and information content by the Sequencing Quality Control Consortium. Nature Biotechnology, 32, 903–914. Available from: 10.1038/nbt.2957

47. Soneson, C., Love, M.I. & Robinson, M.D. (2015) Differential analyses for RNA-seq: transcript-level estimates improve gene-level inferences. F1000Research, 4, 1521. Available from: 10.12688/f1000research.7563.2

48. Stevenson, B.J., Pignatelli, P., Nikou, D. & Paine, M.J.I. (2012) Pinpointing P450s associated with pyrethroid metabolism in the dengue vector, *Aedes aegypti*: developing new tools to combat insecticide resistance. PLoS Neglected Tropical Diseases, 6, e1595. Available from: 10.1371/journal.pntd.0001595

49. Strode, C., Wondji, C.S., David, J.P., Hawkes, N.J., Lumjuan, N., Nelson, D.R. et al. (2008) Genomic analysis of detoxification genes in the mosquito *Aedes aegypti*. Insect Biochemistry and Molecular Biology, 38, 113–123. Available from: 10.1016/j.ibmb.2007.09.007

50. Sun, H., Mertz, R.W., Smith, L.B. & Scott, J.G. (2021) Transcriptomic and proteomic analysis of pyrethroid resistance in the CKR strain of *Aedes aegypti*. PLoS Neglected Tropical Diseases, 15, e0009871. Available from: 10.1371/journal.pntd.0009871

51. Vontas, J., Katsavou, E. & Mavridis, K. (2020) Cytochrome P450-based metabolic insecticide resistance in *Anopheles* and *Aedes* mosquito vectors: muddying the waters. Pesticide Biochemistry and Physiology, 170, 104666. Available from: 10.1016/j.pestbp.2020.104666

52. Wilkinson, M.D., Dumontier, M., Aalbersberg, I.J., Appleton, G., Axton, M., Baak, A. et al. (2016) The FAIR Guiding Principles for scientific data management and stewardship. Scientific Data, 3, 160018. Available from: 10.1038/sdata.2016.18

